# The number π characterizes global gene transcription

**DOI:** 10.64898/2026.12.17.774987

**Authors:** Mauricio Fernández, Ricardo Armisen, Mario I Fernández

## Abstract

Global gene transcription is widely regarded as an inherently stochastic process lacking formal mathematical frameworks. However, only ∼20% of genes contain a TATA box and exhibit noisy expression, whereas the majority display stable transcription, suggesting greater regularity than previously assumed. Natural regularities are frequently governed by numerical constants, including π, which characterizes rotational motions—a ubiquitous feature of DNA unwinding during polymerase recruitment. Here, we investigate whether π describes the global relationship between protein-coding gene repertoires and active transcriptomes. Drawing an analogy to Buffon’s needle problem—which uses π to model a rotating needle intersecting equidistant parallel lines—we propose that DNA unwinding induces rotational motions governing productive encounters with equidistantly spaced RNA polymerases. Under this model, the ratio of total coding genes (*N*) to expressed genes (*C*) approximates π, implying that ∼63.66% (2/π) of coding genes are transcribed. Analyzing genomic and transcriptomic datasets across eight model organisms spanning distinct taxonomic kingdoms (*Homo sapiens, Mus musculus, Daphnia magna, Drosophila melanogaster, Caenorhabditis elegans, Escherichia coli, Allium cepa*, and *Arabidopsis thaliana*), we obtained a mean estimate of 3.02 (95% CI: 2.78–3.26), encompassing π, while expressed genes averaged 67% (range: 60%–70%) a value also predicted by π (2/π). These findings establish π as a fundamental geometric descriptor, linking genome coding capacity to global transcriptional output.

## Introduction

Cellular biology and genetics largely lack formal mathematical frameworks capable of describing the behavior of their global phenomena, which has hindered the discovery of universal rules governing these processes. Gene transcription is no exception, as predictive models that accurately describe this phenomenon remain absent. This gap stems from the high stochastic variability with which transcripts are generated, rendering their levels seemingly unpredictable. Consequently, the prevailing paradigm holds that gene expression levels cannot be predicted from first principles, resulting in minimal efforts to address this problem mechanistically. This issue is further compounded by the fact that transcriptional research has focused primarily on downstream transcript abundance rather than on the physical process of transcription itself. Furthermore, the rapid adoption of artificial intelligence may further obscure our ability to causally explain this phenomenon; because machine learning outputs are derived from data-driven correlations without mechanistic causality, they ultimately fail to account for the underlying physical principles that originate transcription.

Nevertheless, lesser-known studies provide evidence challenging the notion that gene transcription is entirely unpredictable. López-Maury, Marguerat, and Bähler (2008) categorized expressed genes into two major groups: those containing a TATA box, which exhibit noisy or highly variable expression, and those lacking this motif, which display substantially more stable expression. The expression of TATA-box-containing genes has been linked to elevated levels of intrinsic transcriptional noise. A proposed mechanistic model suggests that a lower dissociation rate of the TATA-binding protein (TBP) stabilizes the transcriptional scaffold, enabling the repeated recruitment of RNA polymerase II and subsequent transcription reinitiation. This process drives sustained transcriptional bursts, thereby increasing expression variability (Blake et al., 2006).

A critical aspect of this dichotomy is that TATA-box-containing genes represent a minor fraction of the genome. In Saccharomyces cerevisiae, for instance, only approximately 20% of all genes possess a TATA box, and these are predominantly associated with stress responses (Basehoar, Zanton, & Pugh, 2004; López-Maury, Marguerat, and Bähler 2008). The remaining 80% lack a TATA box, exhibit lower transcriptional noise, and are heavily enriched in housekeeping genes. The predominance of genes with stable expression suggests that transcription may be far less stochastic and unpredictable than currently assumed.

Phenomena characterized by underlying regularities are typically governed by numerical constants that allow them not only to be described but also predicted. Examples of such constants abound in physics and chemistry, including Euler’s number (*e*), which describes continuous growth and decay; the speed of light (*c*), representing the maximum velocity at which energy and information propagate through the universe; the Planck constant (*h*), which relates a photon’s energy to its frequency; and the Avogadro constant (*N*_*A*_), which defines the exact number of constituent particles per mole of a substance (Mohr et al., 2025). Among the most ubiquitous constants across diverse scientific domains is π, which is fundamental to modeling simple harmonic motion and the quantum uncertainty principle (Young & Freedman, 2016; Griffiths & Schroeter, 2018), electronic wave functions and molecular velocities in gaseous systems (Atkins & de Paula, 2014), as well as fluid mechanics in the circulatory system via Poiseuille’s law and the surface-area-to-volume ratio that constrains cell size (Nelson, 2014). This ubiquity raises a compelling question: could π also play a fundamental role in describing gene transcription?

To address this question, it is necessary to revisit the geometric origin of π. Defined as the ratio of a circle’s circumference to its diameter (∼3.14159), π naturally emerges in experiments involving circular geometry or rotational motion. A classic example is Buffon’s needle problem (Buffon, 1777; Solomon,1978), in which a needle of length *l* is dropped repeatedly at random onto a flat surface ruled with parallel lines spaced at a uniform distance *d* (where *l* ≤ *d*). By recording the total number of drops (*N*) and the number of times the needle intersects with a line (*C*), the ratio approaches π (when *l = d*) or 2 π (when *l = d/2*) as *N* increases. Here, the falling needle represents a rotational phenomenon governed by π: as the needle rotates through the air to land at a random angle, its orientation sweeps a circular arc. Integrating across all possible landing angles introduces circular geometry, causing π to emerge naturally in the intersection probability. When the needle length is less than or equal to the line spacing (*l* ≤ *d*), π is calculated using Equation 1; when the needle length equals the line spacing (*l = d*), the expression simplifies to Equation 2:

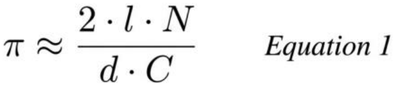

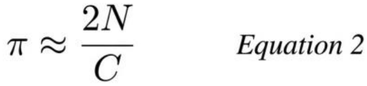

Although the exact mechanical trajectory of DNA during transcription remains to be fully resolved, the continuous unwinding required for polymerase binding likely induces rotational and circular motions. These dynamics involve unwinding DNA from histones during chromatin decompaction to expose promoter regions for polymerase binding. Furthermore, this torsional unwinding relaxes the DNA segment immediately trailing the enzyme, facilitating the recruitment of additional polymerases to adjacent promoters (Alberts et al., 2015; Liu & Wang, 1987). Analogous to the parallel lines in Buffon’s experiment, these polymerases may become uniformly spaced due to Brownian motion (Berg, 1993, Phillips et al., 2012), whereby random thermal collisions maximize intermolecular spacing and distribute polymerases equidistantly along the available chromatin landscape. In this framework, “misses” (drops that fail to cross a line) correspond to rotational movements of the DNA strand that do not result in physical engagement with a polymerase. This implies that a substantial fraction of genes remains unexpressed—including loci where the DNA fails to open sufficiently for polymerase access yet still undergoes passive rotation driven by downstream strand unwinding.

In summary, if gene transcription is mechanically analogous to Buffon’s needle problem, a transcriptional model governed by π must rely on three core assumptions: (i) the opening and unwinding of the DNA strand follow a circular or rotational trajectory; (ii) available RNA polymerases are distributed equidistantly, potentially facilitated by Brownian motion; and (iii) the length of DNA segments susceptible to transcription matches the spacing between polymerases. Based on these premises, we hypothesize that π is a fundamental constant governing global gene transcription and can be modeled using Equation 2. If this hypothesis holds, substituting *N* with the total number of protein-coding genes in each species and *C* with the number of actively expressed genes should yield a value approximating π. To falsify this hypothesis and evaluate its universality, we analyzed extensive genomic and transcriptomic datasets across multiple model organisms spanning distinct taxonomic kingdoms.

## Methods

To evaluate the involvement of π in describing global gene transcription according to Equation 2, we compiled genomic and gene expression datasets across diverse organisms without selecting any specific experimental or physiological condition, no unpublished data or data requiring authorization for use were utilized. The selected species represent well-characterized model organisms spanning distinct taxonomic kingdoms with extensive genomic and transcriptomic annotations, including *Mus musculus, Caenorhabditis elegans, Allium cepa, Escherichia coli, Drosophila melanogaster, Daphnia magna, Homo sapiens*, and *Arabidopsis thaliana*. Data were mainly obtained from comprehensive review articles and reference genome databases for each species; detailed data extraction procedures and primary sources are provided in the Supplementary Material (File S1). Finally, we calculated the total percentage of expressed genes relative to the total number of protein-coding genes for each species, as well as the cross-species average, to identify potential quantitative regularities across taxa.

A transcriptional outcome consistent with π requires not only agreement with Equation 2, but also validation through a derived expression that calculates the success ratio. According to Equation 3, this ratio corresponds to approximately 64% of all trials—or needle drops, in the case of Buffon’s problem. To test whether this 64% success rate holds in gene transcription, we calculated the empirical probability of transcription for each species by dividing its number of expressed genes (*C*_*i*_) by its total number of protein-coding genes (*N*_*i*_).

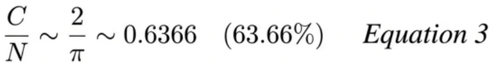

Evaluating 2/π yields a constant value of approximately 0.6366 (63.66%), indicating that the empirical percentage of expressed genes across species should converge near 64%. Geometrically, Equation 3 implies that roughly 64 out of every 100 needle drops will intersect a line while the remainder fall within the open spacing; in transcriptional terms, approximately 64 out of every 100 DNA unwinding events will result in productive polymerase binding. Equivalently, the total number of trials (*N*) is, on average, π/2 (≈ 1.57) times greater than the number of successful intersections (*C*). Consequently, multiplying the number of expressed genes (*C*) by 1.57 should approximate the total number of protein-coding genes (*N*) for each species. Conversely, the expected number of expressed genes for a given species *i* can be estimated directly from its total coding gene repertoire (*N*_*i*_) by calculating 63.66% of *N*_*i*_, or equivalently, N_i_ /1.57.

## Results

Applying Equation 2 to the genomic and transcriptomic datasets across the eight model organisms suggests that π serves as a robust quantitative descriptor of the global relationship between protein-coding gene repertoires and active transcriptomes (Table 2). Across all evaluated taxa, the estimated parameter yielded a cross-species mean of 3.02, whose confidence interval (2.78–3.26) encompasses the theoretical value of π (≈ 3.1416). Furthermore, empirical expression proportions indicate that approximately 60% to 70% of all protein-coding genes are actively transcribed at any given time, with an overall cross-species average of 67%, closely aligning with the theoretical prediction of 63.66% (*2/π*) derived from Equation 3.

**Table 1.** Summary of genomic and transcriptomic datasets across the selected model organisms. The Species column lists the genus and species of each organism included in the analysis. The Estimated number of coding genes column indicates the total number of protein-coding genes (*N*) for each species, and the Number of expressed genes column reports the approximate number of actively expressed genes (*C*). Detailed calculation procedures and primary literature sources for these values are provided in the Supplementary Material (File S1).

| **Species** | **Estimated Number of Coding Genes (*N*)** | **Number of Expressed Genes (*C*)** |
|---|---|---|
| *Homo sapiens* | 20,000 | 13,519 |
| *Mus musculus* | 21,869 | 12,713 |
| *Daphnia magna* | 31,337 | 18,817 |
| *Drosophila melanogaster* | 14,027 | 9,461 |
| *Caenorhabditis elegans* | 19,977 | 14,850 |
| *Escherichia coli* | 4,651 | 3,390 |
| *Allium cepa* | 65,730 | 47,066 |
| *Arabidopsis thaliana* | 27,655 | 17,045 |

**Table 2.** Approximated values of π calculated using Equation 2 across the selected model organisms. The Species column lists the model organisms included in this study. The Estimated number of coding genes column indicates the total number of protein-coding genes (*N*_*i*_) for each species *i*, curated from published genomic datasets (File S1). The Number of expressed genes column indicates the number of actively expressed genes (*C*) for species *i*, also derived from published transcriptomic reviews (File S1). The Estimated value column reports the species-specific estimate of π calculated via Equation 2, yielding a cross-species mean of 3.02 (CI: 2.78–3.26) with a coefficient of variation below 9.38%. The Predicted number of coding genes column presents the predicted number of protein-coding genes obtained by multiplying the number of expressed genes (*C)* by 1.57 (or *C* * π/2). Finally, the % Expressed column represents the percentage of actively expressed genes relative to the total protein-coding gene repertoire for each species.

| **Species** | **Estimated number of coding genes** | **Number of expressed genes** | **Estimated value** | **Predicted number of coding genes** | **% Expressed** |
|---|---|---|---|---|---|
| *H. sapiens* | 20,000 | 13,519 | 2.96 | 21,225 | 68 |
| *M. musculus* | 21,869 | 12,713 | 3.44 | 19,959 | 58 |
| *D. magna* | 31,337 | 18,817 | 3.33 | 29,543 | 60 |
| *D. melanogaster* | 14,027 | 9,461 | 2.97 | 14,854 | 67 |
| *C. elegans* | 19,977 | 14,850 | 2.70 | 23,315 | 74 |
| *E. coli* | 4,651 | 3,390 | 2.74 | 5,322 | 73 |
| *A. cepa* | 65,730 | 47,066 | 2.79 | 73,894 | 73 |
| *A. thaliana* | 27,655 | 17,045 | 3.24 | 26,761 | 62 |

## Discussion

Our results suggest that the empirical values derived from Equation 2 closely approximate the true value of π, a finding further corroborated by the fact that the proportion of actively expressed genes across all evaluated species converges near the 64% benchmark predicted by Equation 3. Together, these findings suggest that the quantitative relationship between a species’ protein-coding gene repertoire and its active transcriptome may be fundamentally governed by π. Within this framework, π operates as a geometric scaling factor that captures the rotational and circular unwinding dynamics of DNA required for productive engagement with RNA polymerases.

Observed deviations between our species-specific estimates from Equation 2 and the exact value of π likely reflect methodological heterogeneity across the literature used. Because our analysis integrates large-scale transcriptomic datasets compiled from independent studies, the primary sources inevitably applied varying statistical thresholds—such as adjusted p-values, nominal p-values, or fold-change cutoffs—to classify genes as expressed versus unexpressed. Currently, no universal consensus governs the selection of these cutoffs; instead, threshold choice often relies on arbitrary or investigator-specific criteria lacking a robust biological rationale. Even established best-practice guidelines for RNA data analysis fail to provide biologically grounded thresholds, focusing instead on procedural standardization based on conventional statistical cutoffs. Reliance on arbitrary decisions can substantially alter the reported count of actively expressed genes (Sha, Phan, & Wang, 2015). Consequently, modeling global transcription through π offers a principled quantitative benchmark to improve the accuracy and standardization of transcriptomic thresholding; based on our empirical findings, the active transcriptome of a given species should consistently encompass approximately 64% of its total protein-coding gene repertoire, an estimate closely aligned with the 70%–80% range previously reported by Ramsköld et al. (2009).

A key theoretical argument supporting the role of DNA rotational dynamics in facilitating polymerase engagement—the mechanism modeled here via π —lies in contrasting rotational versus fixed-angle geometry. If neither the needle nor the DNA strand underwent rotational motion and instead landed at a constant, fixed angle, the relationship between *N* and *C* would lose its dependence on π and reduce to a purely linear proportion. In the absence of free rotation, the probability of intersecting a line (or engaging an RNA polymerase) would simply equal the ratio of the needle length (the exposed DNA segment, *l*) to the uniform spacing between lines (inter-polymerase distance, *d*), yielding a baseline encounter probability *P = l/d* (or *x*). Under such a non-rotational regime, doubling the length of the needle or exposed DNA segment would strictly double the encounter probability to 2x (provided 2*l* ≤ *d*). However, when the encounter process is governed by circular or rotational motion—and consequently by π —this direct linear scaling breaks down as the contact length increases, as intersection probability becomes constrained by rotational projection across angular orientations.

The descriptive power of π in global transcription reinforces the predominance of stably expressed genes across genomes, aligning with the framework proposed by López-Maury, Marguerat, and Bähler (2008), which estimates that roughly 80% of genes exhibit stable, low-noise expression. To the best of our knowledge, this study is the first to establish a quantitative link between π and gene transcription. Although our current model captures a global, genome-wide relationship, we cannot rule out that π may also govern downstream quantitative layers of gene expression, including steady-state transcript abundance per gene, the translational dynamics of mRNA engagement with ribosomes, or other dynamics at higher cellular levels.

## Conclusions

Our findings support our central hypothesis, demonstrating that the mathematical constant π accurately describes global gene transcription across diverse taxonomic kingdoms via Equation 2. The broad consistency of this relationship across model organisms indicates that π serves as a fundamental geometric descriptor linking protein-coding gene repertoires to active transcriptomes.

## Declaration of Use of Generative AI and AI-Assisted Technologies

None of the scientific ideas, hypotheses, or data analyses presented in this manuscript were conceived or generated by artificial intelligence tools. During the preparation of this work, the authors used the artificial intelligence tool Gemini solely to improve the readability and language editing of the text. All authors thoroughly reviewed and edited the content as needed and took full responsibility for the final version of the published article.

## Conflicts of interest

The authors declare no conflicts of interest.

## Funding

This research received no external funding.

## Notes

### Competing Interest Statement

The authors have declared no competing interest.

